# Self-organized mucus vortices for label-free quantification of mucus transport in ALI cultures

**DOI:** 10.64898/2026.12.22.776088

**Authors:** Alice Briole, Camille Darthenay Kiennemann, Annie Viallat, Etienne Loiseau

## Abstract

Mucociliary clearance protects the airways, and quantifying it is key to study respiratory diseases and test treatments. In air–liquid interface (ALI) cultures of human bronchial epithelium, however, measurements rely on heterogeneous protocols that prevent comparisons between studies and often modify the mucus and the underlying organization of the cilia. Here we turn a feature of these cultures into a measurement: the mucus can self-organize into vortices that rotate as a solid body, so that one number, the angular velocity *ω*, describes the motion of the mucus over the whole organized area. We show how to obtain these vortices with an adaptive protocol (73% of mature commercial cultures; 83% of cultures grown in the laboratory) and how to measure *ω*, the radius *R* and the thickness *h* of the mucus with a ready-to-use code. Together, these give the flow rate *Q* = *hωR*^2^*/*2, which quantifies mucus transport. The measurement is label-free: it follows the natural debris of the mucus, by particle image velocimetry (PIV) or by tracking a few debris. Because it requires no washing or added tracers, it preserves the natural organization of the cilia and the mucus, opening the way to quantitative comparisons of mucus transport under various conditions, such as drug treatments, pollutants, or infections.

## 1 Introduction

The airways are lined with a layer of mucus that millions of motile cilia propel continuously towards the pharynx. This process, known as mucociliary clearance, removes inhaled particles and pathogens, and its impairment is a hallmark of asthma, COPD, cystic fibrosis and primary ciliary dyskinesia (Hill et al., 2022). Quantifying mucus transport, however, remains difficult: it has been measured in many ways (Table 1), and the resulting numbers cannot be compared directly, because they measure different things in different conditions. In humans, clearance is measured as the fraction of an inhaled radiolabelled aerosol removed over 30 to 90 min (Robinson et al., 1997; Bennett et al., 2020), as the velocity of a radiolabelled bolus along the trachea (Foster et al., 1980), or as the transit time of saccharin (Ramesh, 2025). In animal models, it is measured as the speed of natural debris or beads deposited on the surface of the trachea, excised or in situ (Kelly et al., 2021; Rogers et al., 2022).

**Table 1.**
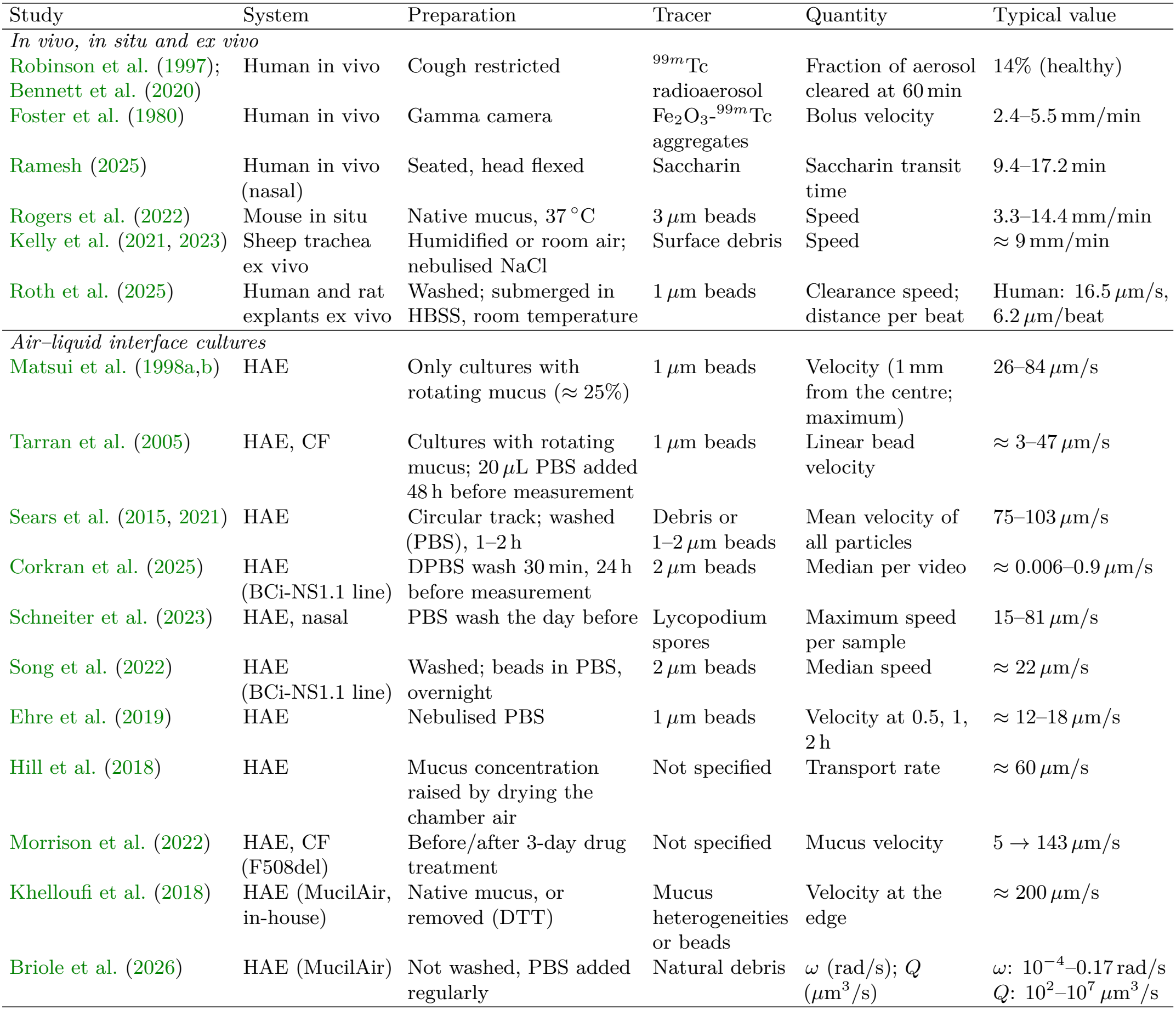
How mucus transport has been quantified. HAE: human airway epithelial cells (bronchial unless stated); CF: cystic fibrosis; DTT: dithiothreitol; HBSS: Hank’s balanced salt solution. Values are those reported in each study, some read from figures (≈).

| Study | System | Preparation | Tracer | Quantity | Typical value |
|---|---|---|---|---|---|
| *In vivo, in situ and ex vivo* |  |  |  |  |  |
| Robinson et al. (1997); Bennett et al. (2020) | Human in vivo | Cough restricted | <sup>99*m*</sup>Tc radioaerosol | Fraction of aerosol cleared at 60 min | 14% (healthy) |
| Foster et al. (1980) | Human in vivo | Gamma camera | Fe<sub>2</sub>O<sub>3</sub>-<sup>99*m*</sup>Tc aggregates | Bolus velocity | 2.4–5.5 mm/min |
| Ramesh (2025) | Human in vivo (nasal) | Seated, head flexed | Saccharin | Saccharin transit time | 9.4–17.2 min |
| Rogers et al. (2022) | Mouse in situ | Native mucus, 37 °C | 3 *μ*m beads | Speed | 3.3–14.4 mm/min |
| Kelly et al. (2021, 2023) | Sheep trachea ex vivo | Humidified or room air; nebulised NaCl | Surface debris | Speed | ≈ 9 mm/min |
| Roth et al. (2025) | Human and rat explants ex vivo | Washed; submerged in HBSS, room temperature | 1 *μ*m beads | Clearance speed; distance per beat | Human: 16.5 *μ*m/s, 6.2 *μ*m/beat |
| *Air–liquid interface cultures* |  |  |  |  |  |
| Matsui et al. (1998a,b) | HAE | Only cultures with rotating mucus (≈ 25%) | 1 *μ*m beads | Velocity (1 mm from the centre; maximum) | 26–84 *μ*m/s |
| Tarran et al. (2005) | HAE, CF | Cultures with rotating mucus; 20 *μ*L PBS added 48 h before measurement | 1 *μ*m beads | Linear bead velocity | ≈ 3–47 *μ*m/s |
| Sears et al. (2015, 2021) | HAE | Circular track; washed (PBS), 1–2 h | Debris or 1–2 *μ*m beads | Mean velocity of all particles | 75–103 *μ*m/s |
| Corkran et al. (2025) | HAE (BCi-NS1.1 line) | DPBS wash 30 min, 24 h before measurement | 2 *μ*m beads | Median per video | ≈ 0.006–0.9 *μ*m/s |
| Schneiter et al. (2023) | HAE, nasal | PBS wash the day before | Lycopodium spores | Maximum speed per sample | 15–81 *μ*m/s |
| Song et al. (2022) | HAE (BCi-NS1.1 line) | Washed; beads in PBS, overnight | 2 *μ*m beads | Median speed | ≈ 22 *μ*m/s |
| Ehre et al. (2019) | HAE | Nebulised PBS | 1 *μ*m beads | Velocity at 0.5, 1, 2 h | ≈ 12–18 *μ*m/s |
| Hill et al. (2018) | HAE | Mucus concentration raised by drying the chamber air | Not specified | Transport rate | ≈ 60 *μ*m/s |
| Morrison et al. (2022) | HAE, CF (F508del) | Before/after 3-day drug treatment | Not specified | Mucus velocity | 5 → 143 *μ*m/s |
| Khelloufi et al. (2018) | HAE (MucilAir, in-house) | Native mucus, or removed (DTT) | Mucus heterogeneities or beads | Velocity at the edge | ≈ 200 *μ*m/s |
| Briole et al. (2026) | HAE (MucilAir) | Not washed, PBS added regularly | Natural debris | *ω* (rad/s); *Q* (*μ*m<sup>3</sup>/s) | *ω*: 10<sup>−4</sup>–0.17 rad/s<br>*Q*: 10<sup>2</sup>–10<sup>7</sup> *μ*m<sup>3</sup>/s |

**Table 2.** Mature cultures analysed. Letters A–K are arbitrary donor labels. ALI: days at the air–liquid interface at delivery; TEER (Ω cm^2^) and CBF (Hz): supplier quality control; ranges are given when a donor was delivered several times. For each donor, the table gives the number of inserts analysed (which can come from different deliveries), the number in which a vortex formed, the day on which the vortex was first noted (delivery = day 1), and the number of vortices still present at the last observation when followed, in brackets, the number of vortices followed for more than one day.

| Donor | Sex | Age | ALI (d) | TEER | CBF (Hz) | Inserts | With vortex | First noted (day) | Still present (followed) |
|---|---|---|---|---|---|---|---|---|---|
| A | F | 64 | 46 | 254 | 8.2 | 3 | 2 | 3 | 1 (2) |
| B | M | 29 | 36–53 | 276–517 | 9.8–17.2 | 8 | 6 | 2–4 | 5 (5) |
| C | M | 17 | 36 | 215 | 8.4 | 2 | 2 | 2 | 2 (2) |
| D | M | 59 | 50 | 273 | 8.1 | 2 | 2 | 2 | 2 (2) |
| E | M | 22 | 43–64 | 332–428 | 8.1–8.7 | 7 | 4 | 3–7 | - |
| F | M | 21 | 36 | 322 | 9.2 | 2 | 1 | 4 | - |
| G | M | 72 | 36 | 291 | 6.8 | 2 | 1 | 2 | - |
| H | M | 59 | 36 | 288 | 8.6 | 2 | 1 | 2 | - |
| I | M | 35 | 50 | 530 | 8.0 | 1 | 1 | 3 | 1 (1) |
| J | M | 42 | 36 | 256 | 9.7 | 2 | 2 | 2–4 | 2 (2) |
| K | M | 30 | 50 | 774 | 6.9 | 2 | 2 | 2 | - |
| All | 1 F, 10 M | 17–72 | 36–64 | 215–774 | 6.8–17.2 | 33 | 24 | 2–7 | 13 (14) |

Air–liquid interface (ALI) cultures of human airway epithelial cells reproduce the main features of the ciliated epithelium and allow mucus transport to be measured under controlled conditions. In these cultures, transport is most often reported as the speed of beads deposited on the mucus, or of its natural debris, but the protocols differ widely (Table 1): the mucus is left native, washed, removed or replaced, the tracers range from natural debris to 1–3 *µ*m beads, and the speed is a mean, a median or a maximum over particles or videos, or other. Reported values accordingly span from about 0.1 *µ*m s^−1^ (Corkran et al., 2025) to about 200 *µ*m s^−1^ (Khelloufi et al., 2018), and several studies show that wash state, hydration and temperature change the measured speed (Matsui et al., 1998b; Sears et al., 2015; Schneiter et al., 2023; Corkran et al., 2025; Kelly et al., 2021; Hill et al., 2018; Briole et al., 2026). Regarding mucociliary clearance in ALI cultures, reviews call for experimental benchmarks to validate models of ciliary flow (Nawroth et al., 2020) and for standardized rheological assays (Hill et al., 2022); to our knowledge, however, there is no consensus protocol for quantifying mucus transport on ALI cultures, which complicates comparisons between laboratories and between healthy and diseased epithelia.

At the same time, studies of these cultures have shown that the cilia and the mucus self-organize. The hydrodynamic coupling between the beating cilia and the mucus orients the cilia over large distances (Loiseau et al., 2020), and the mucus is then transported in a directed way, in circular flows (swirls) whose size ranges from a few cells to the whole culture. This organization matters for the measurement of transport: where the ciliary coordination is lost or heterogeneous, the transport is too (Sears et al., 2015; Khelloufi et al., 2018). The composition of the mucus also matters: the knock-out of the mucin MUC5B slows the transport and that of MUC5AC reduces its spatial alignment (Song et al., 2022). Most protocols, however, modify the system that is measured: the mucus is washed, or diluted by the liquid in which the beads are deposited, which alters the native mucus and, in some conditions, can disrupt the large-scale ciliary order (Loiseau et al., 2020). A measurement that requires washing or diluting the mucus therefore does not report the transport of the native mucus, and a measurement made in a zone where the flow is not organized reflects a local motion rather than the long-range directed transport that these cultures can sustain.

A few studies have measured transport in cultures where the mucus is organized into a global rotation. In early work, vortices were used to compare transport under different conditions, such as normal and CF cultures or mucolytic treatments (Matsui et al., 1998a; Tarran et al., 2001, 2005; Ehre et al., 2019). Because rotation is observed in only a fraction of standard cultures (about 25% to one third in early reports (Matsui et al., 1998b; Tarran et al., 2001), and fewer than 5% of standard inserts in another (Sears et al., 2015)), circular tracks were designed to obtain continuous circular transport more often (17 of 60 inserts, against 1 of 22 standard inserts (Sears et al., 2015)), and collagen ridges (a modification of the substrate) raised this to 92% of cultures (Sears et al., 2021). This device has since been used to test combination treatments on the transport of *Pseudomonas aeruginosa* biofilms (Rouillard et al., 2024). These studies thus rely on the self-organization of the mucus, yet the fraction of cultures that rotate varies widely between them, suggesting a strong dependence on how the cultures are handled.

In this study, we propose a reference measurement of mucus transport based on the vortices that appear spontaneously in ALI cultures when they are handled appropriately, without any device. Such vortices have three advantages. First, the mucus is organized: it rotates as a solid body, so that a single parameter, the angular velocity *ω*, defines the velocity at every radius. Second, the flow rate *Q* = *hωR*^2^*/*2 (Briole et al., 2026), where *R* is the radius of the vortex and *h* the thickness of the mucus layer, allows vortices of different geometries to be compared. *ω* and *Q* can thus serve as reference quantities to compare transport between vortices, cultures and conditions, unlike a linear speed whose value depends on where, how and on what statistic it is measured. Third, the measurement is label-free: it relies on the natural debris of the mucus, without washing or beads, and thus preserves the organization of the cilia and the mucus. We developed an adaptive protocol with which vortices formed spontaneously in 24 of 33 mature commercial inserts (MucilAir, Epithelix) and in 24 of 29 cultures grown in the laboratory.

We describe how to grow cultures with active transport (Section 2), how to obtain vortices with our adaptive protocol (Section 3), and how to measure *ω, R, h* and *Q* with a ready-to-use code (Section 4). We then give details and validate each step leading to this new label-free measurement of mucus transport in ALI cultures (Section 5).

## 2 Growing cultures with active transport

The development of in vitro models of the human bronchial epithelium using primary cells grown at the air–liquid interface (ALI) represented a major advance in the study of airway epithelial function. Considerable efforts have since been devoted to standardizing culture protocols to improve reproducibility (Rayner et al., 2019; Gras et al., 2012; Redman et al., 2024). In particular, the effects of culture parameters, such as the choice of commercial differentiation medium, whose exact composition is often proprietary, and cell passage number, have been investigated in relation to epithelial differentiation. However, how culture conditions influence the emergence of coordinated mucus transport across the entire culture remains poorly understood. We therefore sought to optimize culture conditions to promote large-scale mucus transport and reduce sample-to-sample variability.

When only two to four wells of a 24-well plate were used for culture, the fraction of the epithelial surface exhibiting ciliary beating, hereafter referred to as ciliary density, remained limited to approximately 20–30% five weeks after the transition to the ALI (Fig. 1A). This density was insufficient to sustain large-scale mucus transport. By contrast, filling the unused wells with water appeared to promote epithelial differentiation, presumably by increasing local humidity around the cultures. Under these conditions, the mean ciliary density reached 60% in 78% of cases (n=7 over 9) (Fig. 1B), and mucus transport organized into a vortex was consistently observed whenever the ciliary density exceeded 40%. The method to favor the emergence of such vortices is described in the following section.

**Figure 1:**
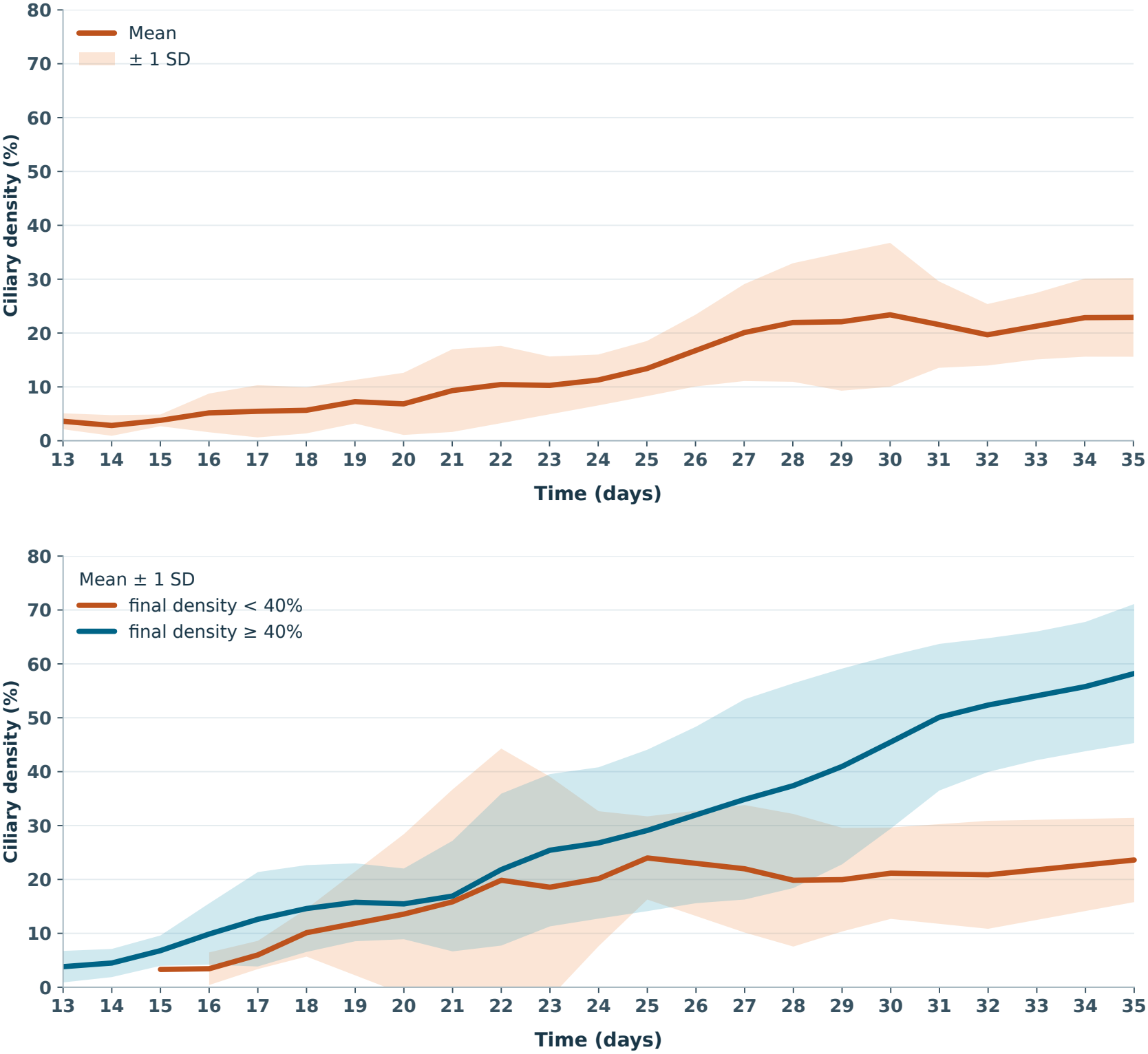
Effect of local humidity on ciliogenesis in air–liquid interface cultures. Ciliary density, defined as the fraction of the epithelial surface exhibiting ciliary beating, was monitored from day 13 to day 35 after the transition to the air–liquid interface (ALI). (A) Cultures grown in 24-well plates with two to four occupied wells in the center and the remaining wells left empty. Mean ciliary density (n=8) remained below 25% throughout the observation period. (B) Cultures grown under increased local humidity by filling the unused wells with water. Cultures were grouped according to their final ciliary density at day 35 (orange, <40%, n=2; blue, ≥40%, n=7). In the latter group, mean ciliary density reached approximately 60% by day 35. Solid lines represent the mean and shaded areas indicate ±1 standard deviation.

## 3 Obtaining vortices

In air–liquid interface cultures, the mucus is coupled to the beating cilia, which induce its transport. A vortex is the self-organized state of this coupled system, in which the mucus rotates. We observed that whether the mucus organizes into a vortex, and how fast, depends on how the culture is handled, and on the state of the mucus layer when the handling starts. Rather than a fixed procedure, we therefore propose an adaptive protocol: the surface is observed, and the handling is chosen from what is seen (Fig. 2A).

**Figure 2:**
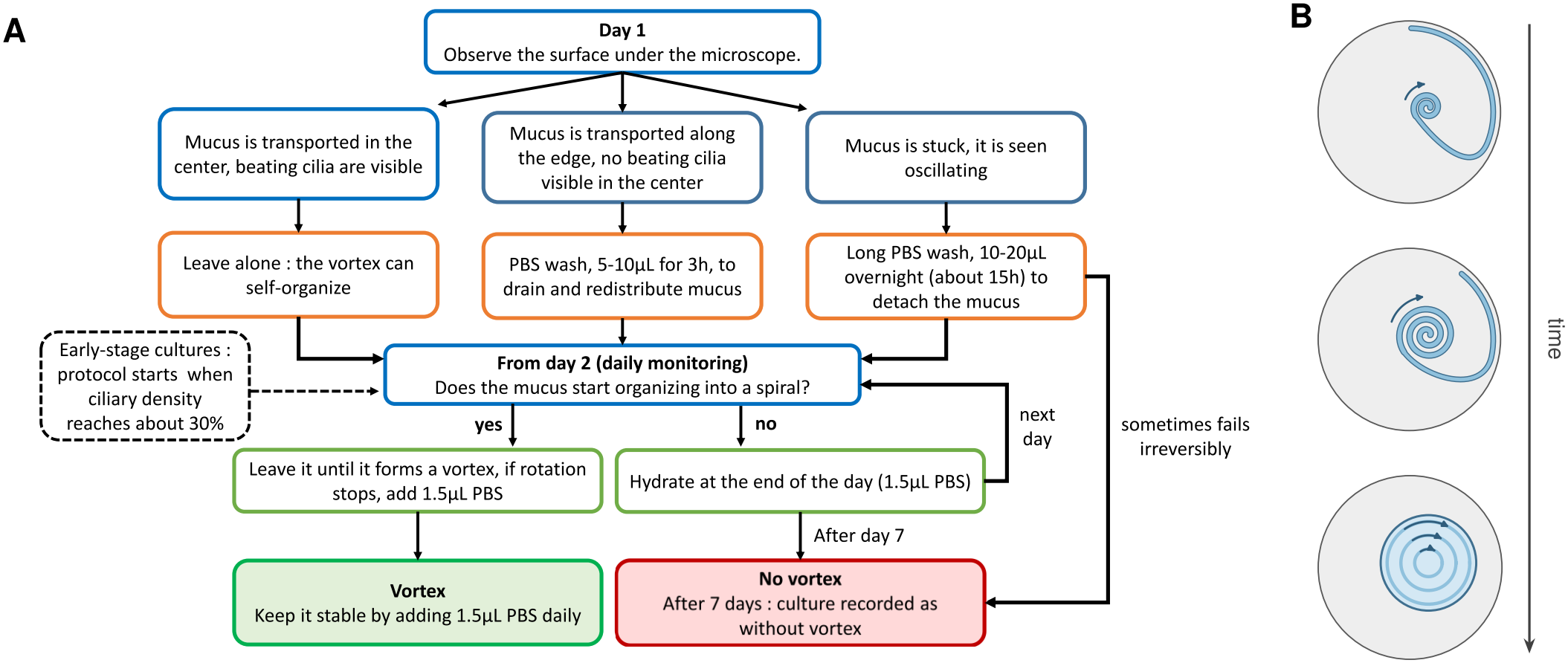
Adaptive protocol. (A) Decision tree. On day 1, the surface is observed and the handling is chosen from what is seen. From day 2, the culture is checked once a day: as long as no spiral is seen, it is hydrated and observed again the next day, and a culture without vortex after 7 days is recorded as such. Early-stage cultures follow the same protocol when ciliary density reaches about 30%, directly at the daily monitoring step. (B) Schematic of the formation of a vortex in a well on successive days after delivery (typically days 2 to 4). A small spiral first forms, and the mucus is dragged along, sometimes as a tail circulating along the edge of the well (top). The tail wraps around the spiral (middle) until the mucus rotates as a vortex (bottom).

The guiding rule is to preserve mucus transport at all times. A mucus layer that stops moving, because it dries or sticks to the surface, may not recover, and the loss can become irreversible. Hydration is therefore done with small volumes of PBS, added to keep the mucus moving, and larger washes are kept for cultures in which transport is already abnormal.

The protocol applies to two kinds of cultures, mature and early stage. In our case, mature cultures were purchased ready to use (MucilAir, Epithelix; 36 to 64 days at the air–liquid interface) and enter the decision tree on the day of delivery. Cultures grown in the laboratory (Section 2) are early-stage cultures and enter it when the ciliary density reaches about 30%. In both cases, the same protocol, described by the decision tree (Fig. 2A) and summarized in the box below, allows getting vortices. What to look for is shown in Fig. 2B: when the cultures are observed daily and handled with the protocol, the mucus first forms a spiral, which evolves into a vortex over about two days.

In our experience, vortices formed in 73% of mature cultures (24 of 33 inserts, 11 donors) and in 24 of 29 cultures grown in the laboratory (4 donors). The time of appearance of the vortex, its stability and the variability between donors and deliveries are detailed in Section 5.1.

**Obtaining a vortex**

*Materials: PBS, microscope, micropipette (1.5–20 µL)*

Follow the decision tree (Fig. 2A). All handling of the cultures is done under a biological safety cabinet.

- **Mature cultures**: start at the top of the tree.
- **Early-stage cultures**: start at the daily monitoring step, when the ciliary density reaches about 30%.

*Tip for adding 1.5 µL PBS. The pipette tip can be hydrophilic, so dip only the very end of the tip into the PBS: the liquid would otherwise spread along the tip. Expel the liquid to form a small drop at the end of the tip, and bring it into contact with the culture from above: it will spread on the surface. Do not press the tip on the cells, to avoid making holes.*

## 4 Measuring transport in a vortex

We provide a ready-to-use code (available on Figshare, see Data availability) that quantifies mucus transport from movies of mucus vortices. It measures *ω* both by following a few debris, a simple option accessible to non-specialists, and by particle image velocimetry (PIV, which uses the natural texture of the mucus as tracers), and compares the two. Our measurement gives the flow rate *Q* = *hωR*^2^*/*2, the volume of mucus crossing a radius *R* per unit time, where *ω* is the angular velocity of the mucus, *R* the radius of the vortex and *h* the thickness of the mucus. Because *Q* accounts for the size of the vortex, it allows comparing vortices of different sizes, provided that these three parameters are quantified. Here we describe how to acquire the movies and how to use the code (box below).

Once a vortex has been obtained (Section 3), the measurement is made at a fixed delay of 2 h after the last PBS addition, because the hydration of the mucus changes the transport (2 h is of the order of the time over which *ω* relaxes (Briole et al., 2026)). This makes measurements comparable between cultures and conditions. While filming, the cultures should be kept in an environmental chamber at 37 °C and 5 % CO_2_.

The chosen vortex is filmed at the magnification of one’s choice (we used ×10, ×20 or ×40). *R* is measured on a film showing the whole vortex, or at least a large part of its edge, and *ω* on a film in which debris can be followed; both can be the same film. *h* is measured with the Z-stage. The measurement of *ω* relies on the natural debris of the mucus, with no beads and no washing, so the system is not disturbed and the method is label-free.

The code returns *R, ω* and the flow rate *Q*. The next section validates that the mucus rotates as a solid body (Section 5.2), from which these parameters follow, and examines the contribution of each parameter to *Q* (Section 5.4).

**Measuring transport in a vortex**

*Materials: microscope with an environmental chamber (temperature and CO*_2_ *control), camera, calibrated Z-stage, analysis code (see Data availability)*

Measure 2 h after the last PBS addition, always at the same delay, and record the time.

1. **Locate** a vortex in which transport is visible under the microscope.
2. **Film the vortex**, entirely or almost, long enough for its rotation to show clearly (the debris at the edge should travel about a quarter of a turn). Note the pixel size.
3. **Measure** *h* on the zone to analyse: focus on the last visible debris in the mucus, then on the surface of the cilia, and read the displacement of the Z-stage between the two (Fig. 3B). It gives *h* in *µ*m.
4. **Film the debris to follow,** where they are clearly visible (they should move by a few pixels between consecutive frames); the film of step 2 can be reused. Note the frame rate.
5. **Analyse** the films with the code: it fits a circle to the temporal projection of the film where the whole vortex, or enough of its edge, is visible (giving *R*, Fig. 3A) and computes *ω* on the film(s) chosen to follow the debris, by tracking a few debris (Section 5.3) and by PIV (Fig. 3C).

*Input: vortex films, frame rates, pixel sizes, measured h. Output: R, ω, Q.*

*Tip for large vortices. Repeat steps 3 and 4 in several zones (p1, p2, p3, p4 in Fig. 3A), at different distances from the centre, then analyse all the films and average the values.*

**Figure 3:**
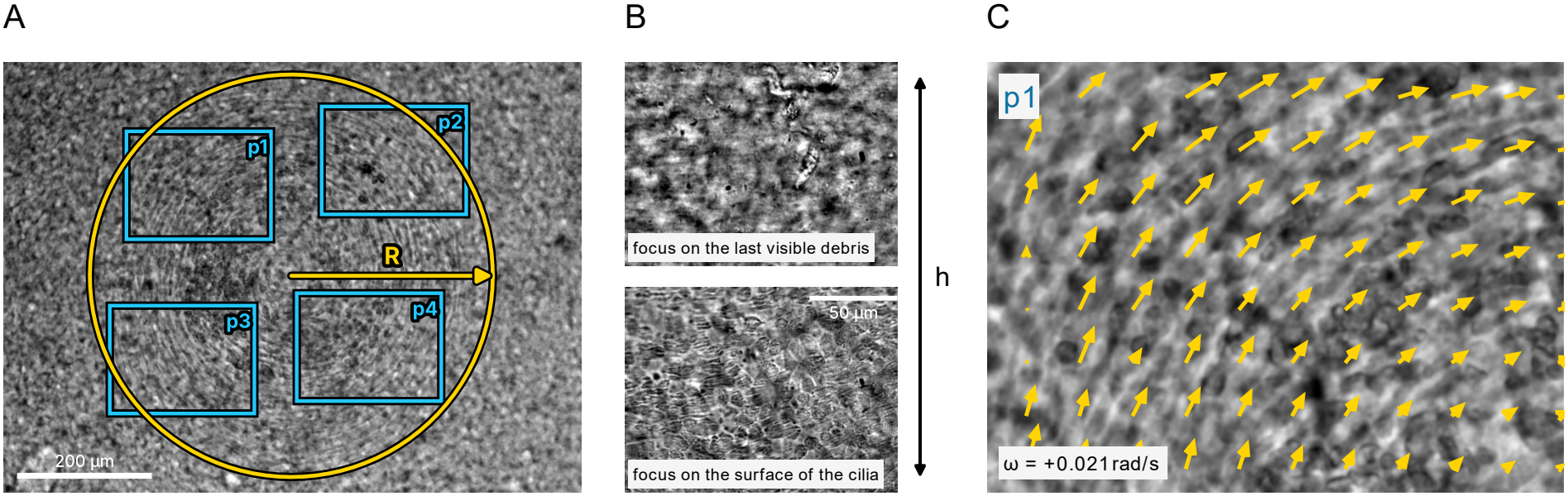
Measuring transport in a vortex. (A) Bright-field image of the whole vortex; the yellow circle marks the edge of the rotating region and gives the radius *R*; blue rectangles show the zones filmed to follow the debris. (B) Measurement of the thickness *h* from the Z-stage displacement between the focus on the last visible debris (top) and the focus on the surface of the cilia (bottom). (C) PIV velocity field in zone p1, from which *ω* is obtained (reference arrow: 5 µm/s).

## 5 Validation

This section validates the method on our own data. We first describe how often vortices formed in mature cultures with our adaptive protocol (Section 5.1). We then use the velocity fields computed by the code to test that the mucus rotates as a solid body (Section 5.2). We show that tracking a few debris can replace PIV to measure *ω* in a label-free and more visual way (Section 5.3), and finally examine how *R, ω* and *h* contribute to *Q* (Section 5.4).

### 5.1 Vortex formation across cultures and donors

We analysed how often vortices formed in mature cultures purchased ready to use (33 inserts from 11 donors, MucilAir, Epithelix) and handled according to the protocol described in Section 3. In a retrospective count, vortices formed in 24 of 33 inserts (73%). The vortex was first noted between day 2 and day 4 after delivery (delivery being day 1) in 22 of 24 cultures. It was followed for more than one day in 14 cultures and was still present at the last observation in 13 of them (up to 5 days). The other cultures were used for measurements after the first observation, which may disrupt the vortex, and their stability is unknown.

The proportion of cultures forming a vortex varied between deliveries, from 25% to 100%. The proportion did not differ clearly with donor age (*<* 30 years: 13/19; ≥ 30 years: 11/14), with the time spent at the air–liquid interface (≤ 46 days: 17/22; *>* 46 days: 7/11), or with the TEER and ciliary beat frequency given by the supplier. Vortex radii ranged from about 200 to 1200 µm and several vortices can coexist in one insert.

Vortices therefore formed in most cultures and in all 11 donors, without a clear dependence on donor age or time at the ALI, showing that our protocol is efficient. This proportion is higher than previously reported for standard inserts and is discussed in Section 6.

In cultures grown in the laboratory, the mean ciliary beat frequency was *f* = 7.6 ± 1.3 Hz, consistent with that measured in commercial cultures. Of the 29 cultures derived from four donors, 24 developed macroscopic mucus vortices, corresponding to a success rate of 83%, slightly higher than that obtained with commercial cultures (73%). This difference may arise from the fact that laboratory-grown cultures are monitored and handled from the onset of ciliogenesis, whereas commercial cultures are already mature when received and mucus can adhere to the apical surface.

### 5.2 Solid-body rotation

Describing a vortex by the single parameter *ω* relies on the mucus rotating as a solid body, that is, on a velocity *v* = *ωr* that increases linearly with the distance *r* to the centre. We tested this on PIV velocity fields.

We computed the velocity field of the mucus (Methods 7.3) in two vortices observed in different cultures and rotating in opposite directions (Fig. 4A,B). Around a centre of rotation fitted on this field, we decomposed the velocity into its tangential (*v_θ_*) and radial (*v_r_*) components. In both vortices, *v_θ_* increases linearly with *r* over several hundred pixels and *v_r_* stays close to zero (Fig. 4C,D).

**Figure 4:**
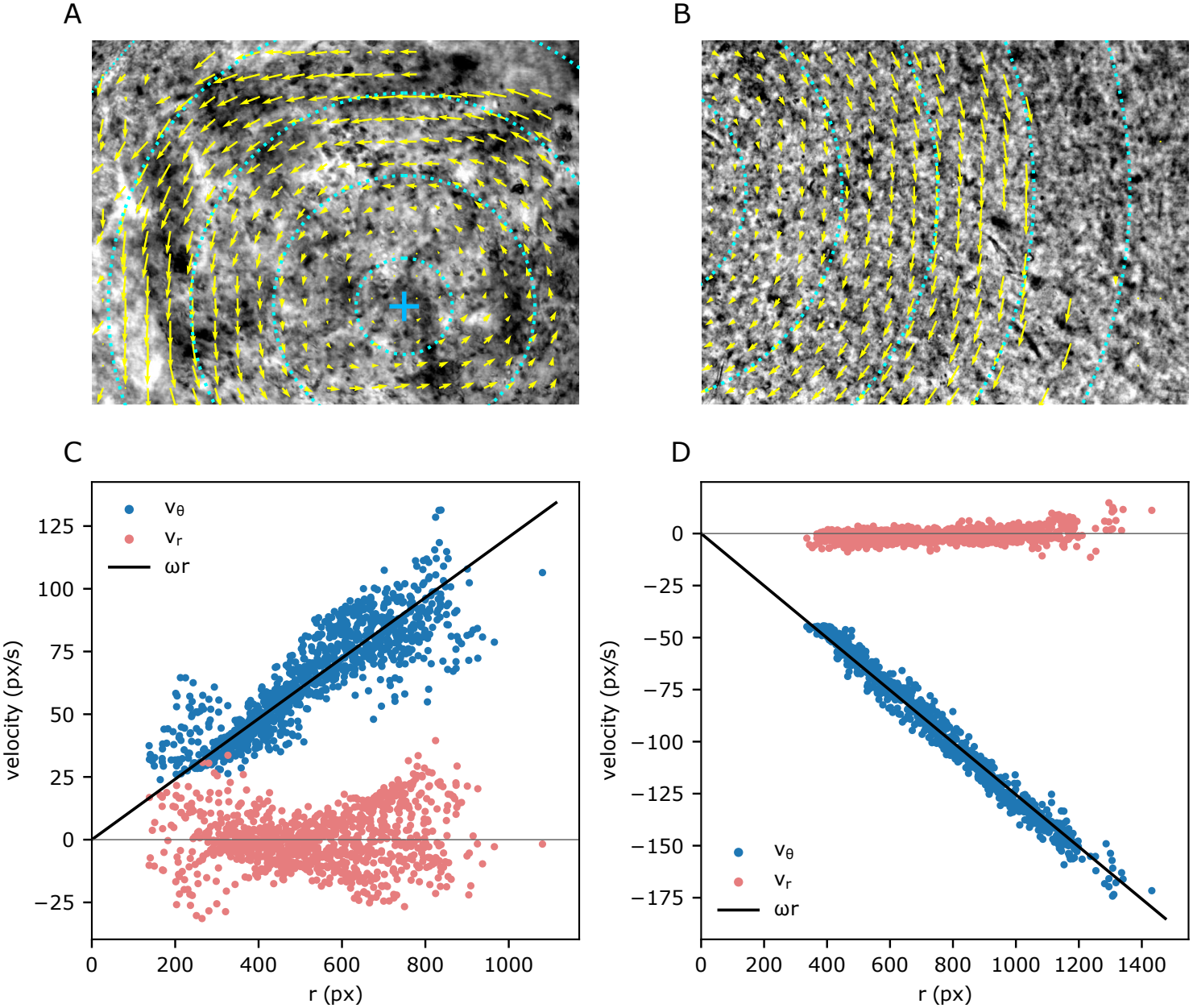
Velocity field and velocity profile of two mucus vortices. (A,B) PIV velocity fields (yellow arrows) of two vortices from different cultures, rotating counter-clockwise (A) and clockwise (B). Dotted circles are concentric circles around the fitted rotation centre (blue cross in A; the centre of B is outside the field of view). (C,D) Tangential (*v_θ_*, blue) and radial (*v_r_*, red) velocity of every PIV window as a function of the distance *r* to the centre, for A and B. Black line: *v* = *ωr* with *ω* = 0.121 rad/s (C) and *ω* = −0.125 rad/s (D).

The mucus therefore rotates as a solid body, and *ω* (the median of *v_θ_/r* over all windows) describes the velocity at all the radii in each vortex. Note that the analysis does not require the centre of the vortex to be inside the field of view, which is often not the case for large vortices; for these, several zones at different distances from the centre should be analysed and averaged (Section 4).

### 5.3 Label-free measurement by debris tracking

In the previous section, *ω* was obtained from the PIV velocity field. PIV requires computing a velocity field, which can be a barrier for users not familiar with it. Since our measurement relies on the natural debris of the mucus, a simpler and more visual alternative, also label-free, is to follow individual debris, and we asked whether it gives the same *ω*.

In each of the two vortices of Fig. 4, we followed three natural debris at different distances from the centre (Fig. 5) and compared the result with PIV. Each trajectory gives its radius *r_i_* and, from the slope of its angular position as a function of time, its angular velocity *ω_i_*. Averaged over the three debris, *ω* differs from the PIV value by −5% and +1.5% in vortices 1 and 2, and an individual *ω_i_* deviates from it by up to 9%.

**Figure 5:**
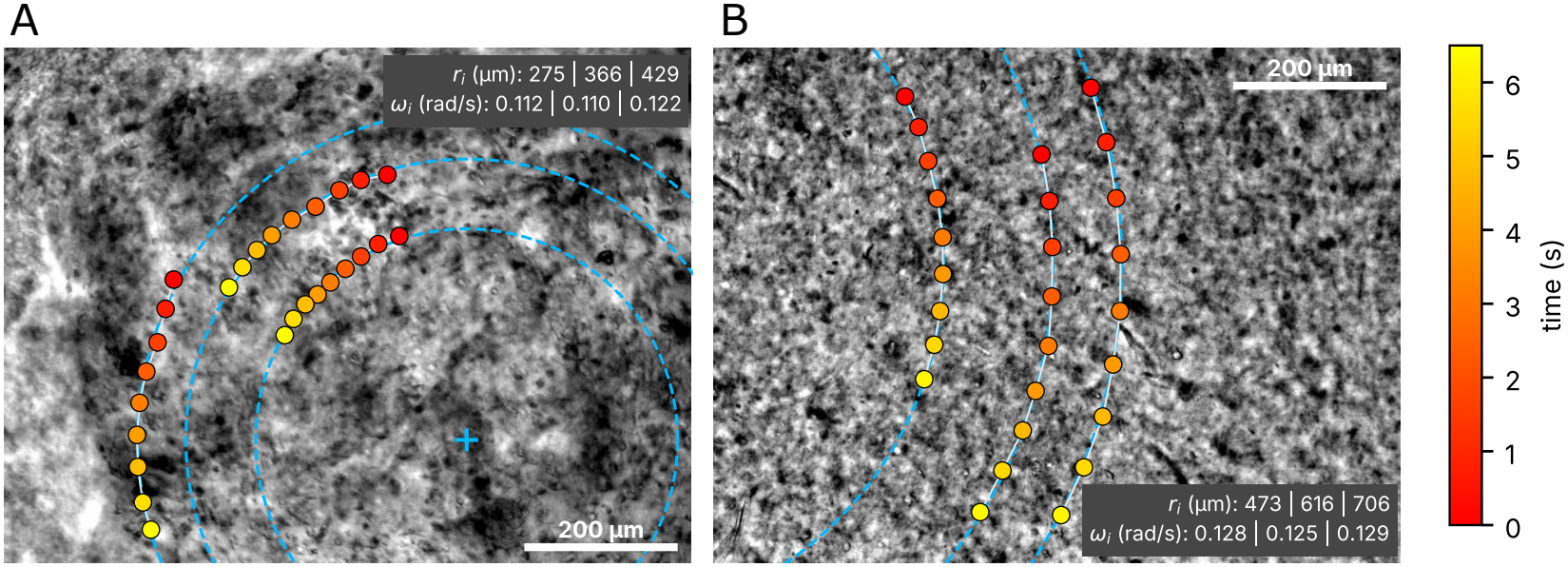
Debris trajectories give the angular velocity directly. Three natural debris at different distances from the centre, followed over about 6 s in vortex 1 (A) and vortex 2 (B) of Fig. 4. Dots show the successive positions of each debris (colour: time; yellow circle: starting point). The dashed circles are concentric, with a centre fitted to the trajectories. For each debris, *ω_i_* is the slope of a linear fit of the angle of its position about the centre as a function of time.

Tracking a few debris therefore gives *ω* within a few percent of PIV in these two vortices. The code returns both values and their difference, which checks the measurement on any new vortex and warns when they differ by more than 10 %; tracking is slower and partly manual, but each trajectory can be checked by eye.

### 5.4 Contributions of *R*, *ω* and *h* to *Q*

A last question is which of the three parameters (*ω, R* and *h*) drives the differences in *Q* between vortices. To answer, we used 11 vortices in which *R, ω* and *h* were all measured. Over these vortices, *Q* spans 4.7 orders of magnitude. In Fig. 6A, each bar shows *Q* of one vortex on a logarithmic axis. Since *Q* is a product, log *Q* = log *h* + log *ω* + 2 log *R* − log 2 is the sum of one term per parameter, so that the contribution of each parameter can be drawn as a segment of the bar. For example, the length of the red segment is log(*ω/ω*_min_), where *ω*_min_ is the smallest angular velocity among the 11 vortices; the green and blue segments are defined in the same way for *R*^2^ and *h*. The first vortex, which has both the smallest *ω* and the smallest *h*, therefore has no red or blue segment.

**Figure 6:**
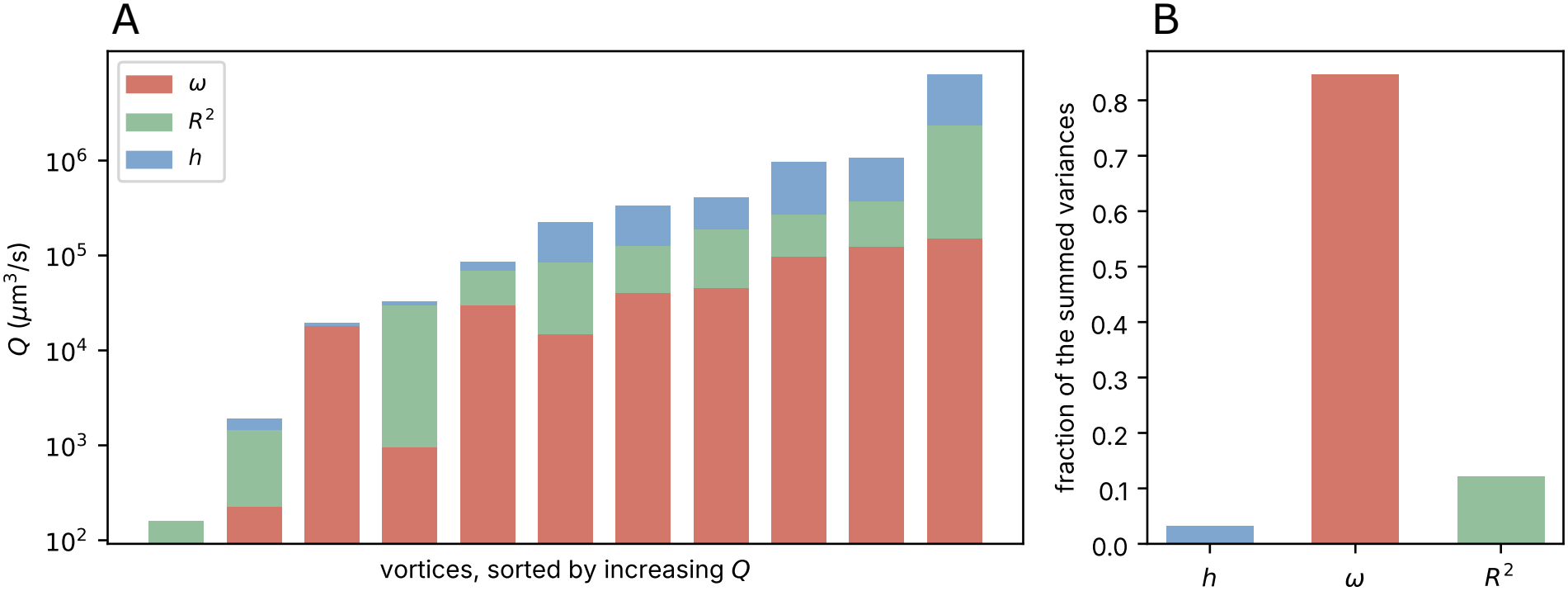
Contributions of *ω*, *R*^2^ and *h* to the flow rate *Q* of the 11 vortices. (A) *Q* of each vortex (top of the bar, logarithmic axis), sorted by increasing *Q*. Since log *Q* = log *h* + log *ω* + 2 log *R* − log 2, each bar is split into one segment per parameter. The length of the red segment is log(*ω/ω*_min_), where *ω*_min_ is the smallest angular velocity among the 11 vortices; the green and blue segments are defined in the same way for *R*^2^ and *h*. (B) Variance of log *h*, log *ω* and 2 log *R* over the 11 vortices, each divided by the sum of the three variances.

The same decomposition quantifies the contributions: the variance of log *Q* over the 11 vortices is the sum of the variances of the three terms, plus covariance terms (which represent 17% of the variance of log *Q* and are left out of the comparison). Fig. 6B shows the variance of each term as a fraction of the sum of the three variances: *ω* accounts for 85%, *R*^2^ for 12% and *h* for 3%.

These results show, at the scale of individual vortices (Fig. 6A, where the red segment is the longest in most vortices) as well as in the comparison between vortices (Fig. 6B, where *ω* accounts for 85% of the variance of log *Q*), that *Q* mainly represents the transport, through *ω*, even though *R* and *h* appear in its formula. *Q* can therefore be used to compare mucus transport in vortices of different geometries.

## 6 Discussion and conclusion

We showed that the spontaneous vortices of mucus in ALI cultures can be used as a tool to measure mucus transport. The adaptive protocol (Section 3) produced vortices in 73% of mature commercial cultures (24 of 33 inserts, 11 donors) and in 83% of cultures grown in the laboratory (24 of 29, 4 donors), where filling the unused wells with water increased the ciliary density (Section 2). A vortex could be followed over several days. In these vortices the mucus rotates as a solid body (Section 5.2), so that a single parameter, the angular velocity *ω*, describes the motion of the whole rotating mucus, and the flow rate *Q* = *hωR*^2^*/*2 follows from *ω, R* and *h*. The measurement is label-free: it relies on the natural debris of the mucus, no beads are added and the mucus is not washed, so the cilia–mucus organization on which the vortex depends is preserved and the same vortex can be measured repeatedly. Following a few debris gives *ω* within a few percent of the PIV value in the two vortices tested, so that *ω* can also be measured without PIV (Section 5.3).

The proportion of cultures with a vortex (73%) is well above those reported for standard inserts: rotational transport was observed in about 25% of primary human bronchial cultures (Matsui et al., 1998b), in about one in three (Tarran et al., 2001), and in fewer than 5% of standard inserts (Sears et al., 2015), depending on the study. Higher proportions were obtained with specific devices: circular tracks (28%) (Sears et al., 2015) and collagen ridges (92%) (Sears et al., 2021). These proportions are not strictly comparable, because the protocols and the criteria used to define rotation differ between studies. However, our adaptive handling of standard inserts gives a high proportion of vortices without any such device.

*ω* and *Q* are intended as reference quantities to compare transport between cultures, donors and conditions: *ω* gives the rotation speed of the mucus, and *Q* combines it with the size of the vortex and the thickness of the mucus layer, so that vortices of different sizes can be compared. In the 11 vortices where *R, ω* and *h* were all measured, *Q* spanned several orders of magnitude, and these differences came mostly from *ω* rather than from *R* or *h* (Section 5.4). This measurement was used in Briole et al. (2026) to study the role of mucus rheology on transport efficiency, which illustrates its use to analyse transport in a given vortex. Because it requires no washing or tracers, it should allow quantitative comparisons of the effect of a drug, a pollutant or an infection on mucus transport, on the same culture before and after exposure.

Still, the method has limits. First, *Q* is a rate of circulation of the mucus in the vortex, not a net clearance: the mucus recirculates and nothing leaves the insert. It is a reference quantity to compare transport, and not a measure of the clearance of particles. Second, the proportion of cultures forming a vortex varied between deliveries, and in some cultures the transport stops irreversibly; the causes will have to be investigated further.

Third, the transport is sensitive to the hydration and to the concentration of the mucus (Matsui et al., 1998a; Tarran et al., 2001; Kelly et al., 2021). Controlling hydration is not trivial, even in an incubator at 100% humidity: one group modified its incubator to recirculate humidified air and eliminate evaporative water loss (Matsui et al., 1998a). Humidity also matters upstream of the measurement: in our laboratory cultures, filling the unused wells of the plate with water increased the ciliary density during ciliogenesis (Section 2). To maintain the vortex, our method is to regularly add small volumes of PBS (Section 3), but *ω* changes after each addition (Briole et al., 2026), which is why we measure at a fixed delay after the last one (Section 4). A standard way to control hydration is therefore still needed, and a reliable measurement of transport, such as the one proposed here, could in turn help to find the hydration conditions in which the transport does not stop. Finally, *h* is estimated by eye on the Z-stage and has a larger uncertainty than *ω* and *R*. This matters little for the comparison of *Q* between our vortices, since *h* contributes little to its variation, but a standard way to measure *h* would be useful.

In conclusion, the spontaneous vortices of ALI cultures, obtained with a simple adaptive handling, offer a label-free way to quantify mucus transport on an undisturbed culture, with two reference quantities, *ω* and *Q*, that can be compared between cultures, conditions and laboratories.

## 7 Materials and methods

### 7.1 Cell culture

#### Commercial cultures (mature)

Reconstituted human bronchial epithelium cultures (MucilAir™) were obtained from Epithelix Sàrl (Switzerland) and cultured at the air–liquid interface (ALI), on inserts of 6 mm diameter. Cultures were maintained at 37°C in a humidified incubator with 5 % CO_2_, with the culture medium (MucilAir™ culture medium) replaced every two days.

#### Cultures grown in the laboratory

Cultures were initiated from primary cells (Promocell C-12640) and cultivated according to the protocol provided by StemCell with few modifications. Briefly, cells are first expanded in flask in PneumacultEx Plus medium (StemCell #05040) until about 70% confluency. Then cells are seeded on transwells (50 000 cells for inserts of 6 mm in diameter) coated with collagen (100 *µl* of collagen solution at 0.3 mg/ml incubated during 1h). Once confluency is reached (∼ 1-2 days) inserts are transitioned to the air liquid interface and Pneumacult ALI medium (StemCell #05001) is used. On 24 wells plate, empty wells are filled with 700 *µ*l of sterile water or PBS. Starting from day 7 post-airlift, we performed gentle apical washing twice a week by incubating 100 *µ*l of PBS on the apical surface less than 5 minutes to prevent accumulation and adhesion of mucus on the tissue. When ciliary density reaches about 30 %, culture are handled the same way as the commercial ones, as described in Fig. 2.

#### 7.1.1 Quantification of ciliary density

Ciliary density is quantified using in-house image processing programs implemented in Python and applied on videomicroscopy acquisitions (magnification ×20 and frame rate 40 fps). We first performed a standard deviation projection over 40 frames to reveal the trajectory of the tip of the cilia. Then, we binarized this image by applying a threshold to compute the fraction of surface area covered by beating cilia.

### 7.2 Imaging

Mucus vortices were imaged in bright field on an inverted Nikon Eclipse Ti microscope with a ×10, ×20 or ×40 objective, using an Andor Sona camera, in an environmental chamber at 37°C and 5 % CO_2_, 2 h after the last PBS addition. The movies were acquired at 25 to 40 images per second for about 10 s, so that the debris move by a few pixels between consecutive images.

### 7.3 PIV analysis

For each film, the static background (temporal median of the images) was subtracted and a Gaussian-filtered copy of each image (*σ* = 6 px) was also subtracted. The remaining texture (natural debris and heterogeneities of the mucus) serves as tracer.

Images were divided into square windows of 64 × 64 px, overlapping by 50 %. For each window and each pair of images separated by Δ images, the displacement was given by the maximum of the cross-correlation of the two windows (Hann window, sub-pixel interpolation of the peak by a parabola), and the velocity is this displacement divided by the time Δ*/f* (*f* = frame rate). Since the rotation is steady over the analysed period, the velocity of each window is taken as the median over up to 12 pairs of images; windows whose normalised correlation peak is weak (*<* 0.2, no reliable texture) are discarded. Δ is chosen automatically so that debris move by about 4 px between the two images of a pair. The PIV parameters (window size, number of image pairs, target displacement) were designed for movies acquired with a *×*10 or *×*20 objective.

### 7.4 Analysis code and application

The analysis is done with a Python application with a graphical interface, and proceeds as follows.

#### Radius

The user clicks on points of the edge of the rotating mucus, displayed on the standard-deviation image of the film in which the edge of the vortex is visible, and a circle is fitted to give *R*.

#### Angular velocity by debris tracking

Debris are followed semi-manually. The user clicks on a debris in the first image; the program follows it by cross-correlation of a patch around the debris (33 × 33 px, after the pre-processing above) and proposes its position 10 images later. The user accepts it or corrects it by clicking on the debris, and the procedure continues until the debris leaves the field or the film ends, so each trajectory is checked by eye. The centre of the vortex is fitted on the trajectories as the point about which the debris stay at a constant distance. For each debris, *ω_i_* is the slope of the angle of its position about the centre as a function of time. *ω* is the mean of the *ω_i_*, and its dispersion their standard deviation. *ω* is positive for a counter-clockwise rotation on the screen.

#### PIV control

*ω* is also measured by PIV on the same film, by fitting a rigid rotation to the velocity field without requiring the centre of the vortex to be in the image. The application warns if the PIV value differs from the tracking value by more than 10 %, has the opposite direction, or if the PIV field is poorly described by a rotation (*R*^2^ *<* 0.5).

#### Flow rate

*h* is entered by the user, and the application computes *Q* = *hωR*^2^*/*2.

#### Code availability

The analysis code and the application, VortexFlowRate (Python, with a Windows executable), are available on Figshare (https://doi.org/10.6084/m9.figshare.35464390), together with the two example films (Supplementary Movies S1 and S2, in TIFF format; pixel size and frame rate are given in the README) to test the code. The PIV parameters were designed and tested with movies acquired with ×10 and ×20 objectives; for other magnifications, the PIV window size (parameter win, in pixels, in piv.py) can be changed in the code.

### 7.5 Use of AI tools

A large language model (Claude, Anthropic) assisted with the development of the analysis code and application, and with the formulation of parts of the text. The authors reviewed, tested and validated all outputs.

## Author contributions

A.B., E.L. and A.V. designed the study. C.D.K. and E.L. grew the laboratory cultures. A.B. performed the experiments on ALI cultures. A.B. and C.D.K. performed the analysis. A.B. developed the code. A.B. and E.L. wrote the manuscript. All authors reviewed the manuscript.

## Data availability

The analysis code and application, together with two example films, are available on Figshare (https://doi.org/10.6084/m9.figshare.35464390). The other data supporting the findings of this study are available upon reasonable request.

