## Supplementary Information for "Self-organized mucus vortices for label-free quantification of mucus transport in ALI cultures"

[1]CINaM, Aix Marseille Univ, CNRS, Turing Center for Living Systems, Marseille, France
[*]Corresponding authors: alice.briole@univ-amu.fr, etienne.loiseau@cnrs.fr


**Supplementary Movie S1.** Example film of a mucus vortex used to test the analysis code. Bright-field film of a mucus vortex in an ALI culture (×10 objective, pixel size 0.645 µm, 25.3 images per second, 6.4 s).

**Supplementary Movie S2.** Example film of a mucus vortex used to test the analysis code. Bright-field film of a mucus vortex in an ALI culture (×20 objective, pixel size 0.3225 µm, acquired at 25.3 images per second for 30 s).
